# Widespread transversion DNA damage and its implications for ancient and historical genomics

**DOI:** 10.64898/2026.12.18.775137

**Authors:** Jayesh Jain, Mads Hartmann, Michael Hofreiter, Michael V Westbury

## Abstract

Studies of ancient and historical DNA routinely account for cytosine deamination, yet other forms of DNA damage receive considerably less attention. Oxidative DNA damage can generate G>T and C>A misincorporations that are retained when analyses are restricted to transversions, potentially biasing downstream analyses. Here, we developed ODam, a tool that quantifies excess G>T and C>A mismatches relative to background transversions directly from mapped sequencing reads, and applied it to 575 modern, historical, and ancient genomic datasets representing 14 taxa. We found widespread evidence of elevated oxidative-style mismatch rates in historical and ancient samples relative to modern samples, although rates varied considerably among datasets. To investigate their downstream consequences, we extended SCAR, a tool for simulating mutations and DNA degradation in sequencing reads, to simulate oxidative-style misincorporations using empirical damage profiles. Simulations using black robin and *Drosophila* genomic data demonstrated that oxidative-style misincorporations can substantially inflate heterozygosity estimates obtained using ANGSD. However, explicit sequencing-error modelling with ATLAS largely mitigated these biases in both species. In contrast, broad patterns of population structure remained robust to simulated damage in our test datasets. Our findings highlight a widespread but underappreciated source of potential bias that may exaggerate estimates of genetic diversity loss through time, while demonstrating that its consequences depend on the dataset and analytical approach. Together, ODam and SCAR provide complementary tools for identifying potentially damage-derived mismatches and evaluating their consequences for genomic inference.

## Introduction

Ancient DNA has transformed our understanding of evolution by allowing genetic information to be recovered directly from the past. Genomic data from extinct species and historical populations have revealed previously unknown evolutionary relationships, population movements, and admixture events, while also allowing changes in genetic diversity and population structure to be investigated through time (1).

Ancient DNA is generally highly fragmented and often also chemically damaged, introducing challenges that can complicate downstream genomic analyses (2, 3). Genomic datasets from degraded samples, both historical museum specimens and fossil samples, are routinely screened for post-mortem cytosine deamination, which produces elevated C>T substitutions at 5′ read termini and complementary G>A substitutions at 3′ termini (4). To minimise the influence of these errors, studies commonly employ approaches such as trimming read termini, rescaling base qualities at potentially damaged positions or restricting downstream analyses to transversions (5). However, while these approaches can reduce biases associated with cytosine deamination, they do not necessarily account for other forms of DNA damage.

In addition to hydrolytic damage such as cytosine deamination, DNA can undergo oxidative damage, particularly the oxidation of guanine to 8-oxoguanine (8-oxoG), which can result in G>T transversions and complementary C>A substitutions (6, 7). Oxidative damage was recognised in ancient DNA as early as 1989 (8), with subsequent studies characterising specific oxidative base lesions (9). Elevated G>T and C>A mismatches have also been reported in ancient environmental DNA (10). However, oxidative damage is not restricted to ancient or degraded DNA. It can also be introduced during sample processing and library preparation, generating erroneous variants in modern sequencing datasets, with tools such as Picard CollectOxoGMetrics developed to identify these artefacts (11). Despite its broader relevance, oxidative damage is not routinely assessed in palaeogenomic studies. Importantly, G>T and C>A errors are retained when analyses are restricted to transversions, potentially biasing estimates of genetic diversity and population structure. Nevertheless, the prevalence of oxidative-style mismatches across diverse genomic datasets, their consequences for population genomic inference, and the extent to which existing analytical approaches can mitigate their effects remain poorly understood.

Here, we investigated 8-oxoguanine-like transversion patterns, from here on termed ‘oxidative-style damage’, across 575 modern, historical, and ancient whole-genome sequencing datasets representing 14 taxa. To facilitate these analyses, we developed ODam (https://github.com/BiodiversityExtinction/ODam), a tool that quantifies the excess of G>T and C>A mismatches relative to transversions not typically associated with oxidative damage, directly from mapped sequencing reads. We also extended SCAR (12), a tool for introducing controlled mutations, fragmentation and ancient DNA damage into sequencing reads, with a module for simulating oxidative-style misincorporations using empirical damage profiles. We then used empirical and simulated data to investigate how these mismatches affect estimates of heterozygosity and population structure, and whether existing analytical approaches can mitigate their effects.

## Results and Discussion

To characterise 8-oxoguanine-like transversion patterns across taxa, we analysed whole-genome sequencing data from 14 taxa spanning mammals, birds, insects, fish and plants (Supplementary Table S1). We first benchmarked ODam across a range of sequencing depths and found that estimates stabilised when analysing approximately one million mapped reads (Supplementary Fig. S1). We therefore randomly subsampled one million eligible mapped reads per sample and quantified oxidative-style mismatches using the combined excess mismatch rate, 0.5 × [((G>T − G>C)/G) + ((C>A − C>G)/C)], where G and C represent the total numbers of observed reference guanine and cytosine bases, respectively. This measure subtracts the background G>C and C>G mismatch rates from their corresponding oxidative-style G>T and C>A rates, before averaging the two differences. Positive values indicate an excess of oxidative-style mismatches relative to these background transversions, rather than a direct estimate of oxidative damage. Historical and ancient samples generally exhibited higher excess oxidative mismatch rates compared to their modern counterparts (Fig. 1). Unlike cytosine deamination, which typically shows strong terminal enrichment, oxidative-style transversion mismatches occurred throughout the reads, with some samples showing increased frequencies towards the read ends and others showing decreased frequencies (Supplementary Fig. S2).

**Figure 1:**
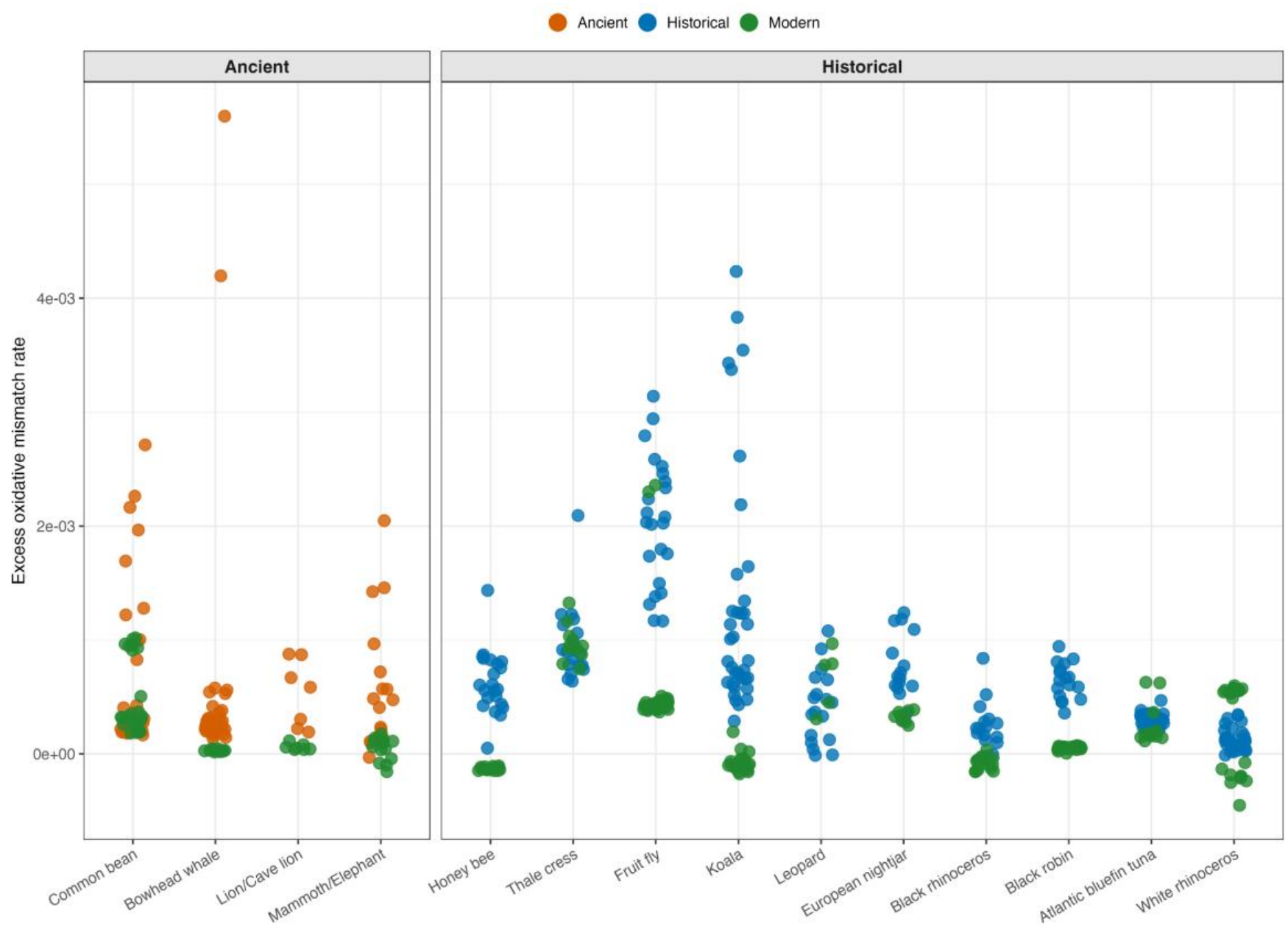
Oxidative-style damage across taxa and sample types. Overall combined excess mismatch rate, 0.5 × [(G>T − G>C)/G + (C>A − C>G)/C], estimated with ODam for each sample in the 14 taxa

To investigate whether oxidative-like damage enrichment was associated with other forms of DNA damage, we compared these patterns with transition-based damage estimates (Supplementary Fig. S3). We observed a moderate positive correlation in ancient samples (r = 0.42), although this relationship appeared to be strongly influenced by eight samples from a single bean dataset. We did not find such a correlation within historical samples.

Although oxidative DNA lesions have first been identified in ancient specimens already decades ago (9), their prevalence and potential consequences for palaeogenomic analyses have received comparatively little attention. Our results indicate that elevated G>T and C>A transversion patterns occur across diverse taxa and sample types, with considerable variation among datasets. Such errors may be particularly problematic for population genomic analyses, as they are retained when restricting analyses to transversions to minimise the effects of cytosine deamination. One potentially important consequence is the inflation of heterozygosity estimates, which could lead to erroneous interpretations of historical genetic diversity.

To investigate whether oxidative-style mismatches influence estimates of genetic diversity, we compared combined excess mismatch rates with individual-level heterozygosity estimated using two approaches: transversion-only heterozygosity from ANGSD and heterozygosity from ATLAS, across black robin, *Drosophila* and white rhinoceros (Supplementary Fig. S4). For ANGSD estimates, historical samples showed strong positive correlations between excess mismatch rate and heterozygosity in black robin (r = 0.95) and *Drosophila* (r = 0.95), whereas white rhinoceros showed a weaker association (r = 0.32). In contrast, ATLAS heterozygosity estimates showed only relatively weak associations with excess mismatch rate in all three species (black robin r = 0.39, *Drosophila* r = 0.45, white rhinoceros r = 0.08). The inferred differences in genetic diversity between historical and modern samples also depended strongly on the analytical approach. In black robin, historical heterozygosity was approximately 20-fold higher than modern heterozygosity using ANGSD, but only twofold higher using ATLAS. In *Drosophila*, the inferred temporal pattern was reversed, with historical individuals exhibiting higher heterozygosity using ANGSD but lower heterozygosity using ATLAS (Supplementary Fig. S4).

To determine whether these relationships could result from damage-derived errors rather than genuine genetic differences, we introduced historical oxidative-style damage profiles into modern sequencing reads, generating 42 simulated *Drosophila* and 21 black robin datasets. Under low, intermediate and high damage profiles, ANGSD heterozygosity estimates increased by a median of 43%, 73% and 142% in *Drosophila* and 26%, 77% and 109% in black robin, respectively. In contrast, ATLAS estimates increased by only 3.6%, 5.3% and 8.2% in *Drosophila* and decreased by 2.7%, 4.5% and 5.1% in black robin (Fig. 2). As the underlying genetic variation remained unchanged, these simulations demonstrate that oxidative-style misincorporations alone can substantially inflate heterozygosity estimates, but that explicit sequencing-error modelling can largely mitigate these biases.

**Fig. 2.**
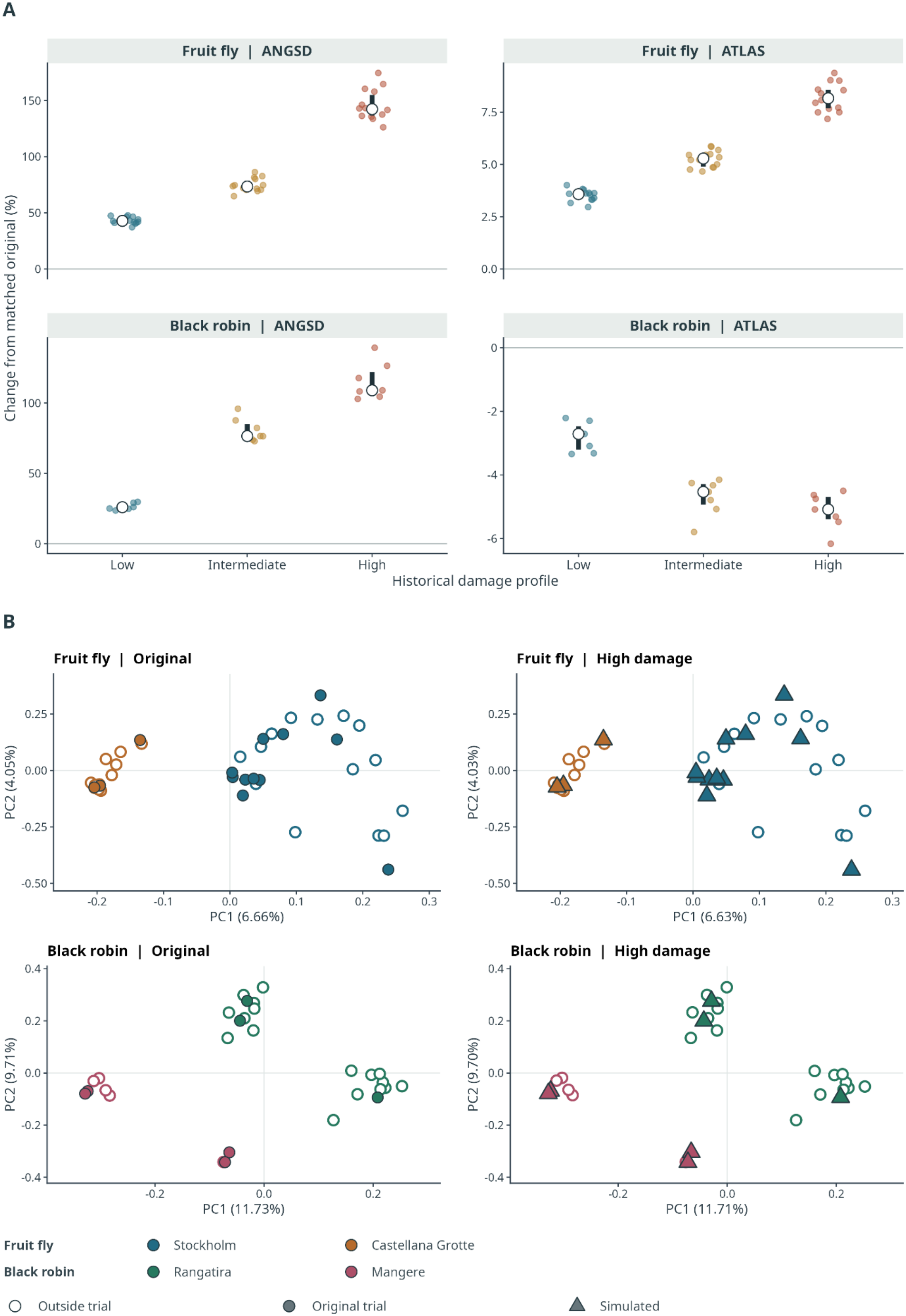
Effects of simulated oxidative-style damage on heterozygosity and population structure. **(A)** Percentage change in heterozygosity estimated using ANGSD and ATLAS after introducing three species-specific historical damage profiles (low, intermediate and high) into 14 *Drosophila* and seven black robin genomes at 8× coverage. Changes are relative to the corresponding unmodified genomes. Coloured points represent individual simulations, white circles and black bars indicate medians and interquartile ranges, and horizontal grey lines indicate no change. **(B)** Genotype likelihood-based PCAs of 40 modern *Drosophila* and 29 modern black robins before (left) and after (right) replacing 14 and seven individuals, respectively, with their simulated counterparts under the highest damage profile. Colours distinguish populations; open circles indicate unmodified individuals retained in both analyses, filled circles indicate original individuals selected for simulation, and triangles indicate their simulated counterparts. PCAs were performed independently, with axis orientations matched using individuals common to both analyses. Axis labels indicate the percentage of variance explained.

Although restricting analyses to transversions reduces errors associated with cytosine deamination, our ANGSD results demonstrate that, as expected, this approach does not eliminate biases associated with oxidative-style mismatches. Such biases may inflate historical heterozygosity estimates and consequently exaggerate the magnitude of genetic diversity loss towards the present, consistent with recent findings that technical artefacts can mimic or obscure genomic erosion (13). However, the substantially reduced bias observed with ATLAS demonstrates that these effects depend on the analytical approach and can be mitigated through explicit sequencing-error modelling.

We therefore also investigated whether oxidative-style mismatches influence estimates of population structure by performing PCAs using modern *Drosophila* and black robin samples, replacing 14 of 40 *Drosophila* and seven of 29 black robins with damage-simulated counterparts generated using three historical damage profiles. Our analyses revealed differentiation between *Drosophila* from Stockholm and Castellana Grotte, which were previously reported to exhibit limited population structure (14). We also identified differentiation between black robins from Rangatira and Mangere, whereas the original analysis, which included historical specimens, reported largely homogeneous modern populations (15). These patterns remained evident across all simulated analyses, with only minor changes in the variance explained by the first two principal components. Although individual PCA positions shifted slightly, simulated samples did not form distinct clusters or obscure the underlying population structure (Fig. 2B).

Taken together, our results demonstrate that oxidative-style transversion mismatches are widespread in ancient and historical genomic datasets and can substantially bias heterozygosity estimates. At approximately 8× coverage, explicit sequencing-error modelling largely mitigated these effects, while population structure remained relatively robust. However, their impact may be greater in lower-coverage or more heavily damaged datasets, particularly when genetic diversity or population differentiation is limited. These findings highlight the importance of assessing oxidative-style damage on a dataset-specific basis. By developing ODam and extending SCAR, we provide researchers with complementary tools to identify these mismatch patterns and evaluate their potential consequences for genomic inference.

## Materials and Methods

Detailed methods are provided in the Supplementary Materials and Methods. We retrieved publicly available whole-genome sequencing data from the NCBI Sequence Read Archive and mapped reads to species-specific reference genomes using PlainMap. We quantified oxidative-style mismatch patterns using ODam on randomly subsampled, quality-filtered mapped reads. For population genomic analyses, we standardised sequencing coverage to approximately 8× and estimated heterozygosity using ANGSD and ATLAS. We used SCAR to introduce empirical historical oxidative-style mismatch profiles into modern black robin and *Drosophila* sequencing reads and evaluated their effects on heterozygosity. We assessed changes in population structure using genotype likelihood-based PCA with ANGSD and PCAngsd.

## Data, Materials, and Software Availability

All sequencing data analyzed in this study are publicly available, and their accession numbers are listed in Table S1. ODam source code and documentation are available at https://github.com/BiodiversityExtinction/ODam.

