## Supplementary information for "Widespread transversion DNA damage and its implications for ancient and historical genomics"

### Supplementary Materials and Methods

#### Oxidative-style damage profiling using ODam

To characterise transversion mismatches potentially associated with oxidative DNA damage, we developed ODam (https://github.com/BiodiversityExtinction/ODam), a Python-based tool that compares aligned sequencing reads directly against the reference genome used for mapping. ODam takes coordinate-sorted BAM files and their corresponding reference FASTA files as input and can process samples individually or in batches. For each aligned base, ODam records G>T and G>C mismatches at reference G sites and C>A and C>G mismatches at reference C sites. In addition to being available as a standalone tool, ODam has been integrated into PlainMap (from v0.3.1 onwards) as an optional step, allowing oxidative-style mismatch patterns to be routinely assessed as part of the mapping workflow (16).

To quantify putative oxidative-style transversion patterns, ODam compares G>T and C>A mismatches against G>C and C>G mismatches, respectively. We selected these alternative transversions as background controls because they occur at the same reference bases but are not characteristic products of 8-oxoguanine damage. Comparing alternative substitutions at the same reference base provides a measure of their relative frequencies, while normalising mismatch counts by the number of observed reference bases allows excess mismatch rates to be compared between samples. ODam calculates three relative enrichment ratios: G>T/G>C, C>A/C>G and (G>T + C>A)/(G>C + C>G), adding a pseudocount of 0.5 to each numerator and denominator to avoid division by zero. However, these ratios can be influenced by differences in background transversion frequencies between samples. We therefore also calculated excess G>T and C>A mismatch rates by subtracting the corresponding G>C and C>G rates, each normalised by the total number of observed reference G or C bases, respectively. The combined excess mismatch rate was calculated as the average of these two differences and used for comparisons between samples. Unlike the enrichment ratios, excess mismatch rates were calculated without pseudocounts, and negative values were retained. Importantly, these comparisons assume that the alternative transversions provide reasonable estimates of background mismatch rates, although their frequencies are not necessarily equal in the absence of oxidative damage. Genuine genetic variation, divergence from the reference, sequence context, and other sequencing artefacts may also influence the observed excess. Thus, ODam provides an approximate measure of oxidative-style mismatch patterns rather than a direct estimate of oxidative DNA damage.

ODam excludes unmapped, secondary, supplementary, duplicate-marked and QC-failed reads, as well as reads with mapping quality below 30 or missing sequence or base-quality information. Individual bases with a quality score below 30 are excluded, together with insertions, deletions, and soft-clipped positions. By default, ODam randomly samples up to one million eligible reads without replacement, using a fixed random seed for reproducibility. Alternatively, all eligible reads can be processed. Whole-read mismatch statistics are calculated independently of positional profiles, using all eligible aligned bases regardless of their distance from the read ends.

To investigate the positional distribution of transversion mismatches, ODam records substitution frequencies by distance from the 5′ and 3′ read ends, considering positions up to 70 bp from each end by default. For reverse-mapped reads, positional assignments are reversed to maintain a consistent orientation relative to the sequenced strand, while mismatch classes remain defined relative to the reference genome. Consequently, oxidative lesions affecting guanine can be represented as either G>T or the complementary C>A substitution, depending on the orientation of the damaged strand relative to the reference. We therefore pooled G>T and C>A mismatches as the putative oxidative damage signal, using G>C and C>G as the corresponding control transversions. For each position, ODam calculates the proportions of G>T and G>C mismatches relative to the total number of observed reference G bases, and C>A and C>G mismatches relative to reference C bases. To assess terminal enrichment, ODam compares the combined transversion enrichment ratio within the first 10 bp of each read end against positions 11–70, excluding positions within 10 bp of the opposite read end.

ODam generates summary tables containing overall and end-specific transversion enrichment ratios, excess mismatch rates, terminal-to-interior fold changes, and descriptive statistics of the positional mismatch proportions. It also produces per-position tables and PDF plots showing the distribution of the four substitution classes along read ends. As oxidative damage can arise during DNA degradation or sample processing and library preparation, ODam can be applied to both modern and historical or ancient sequencing datasets. These outputs allow researchers to identify and compare elevated oxidative-style transversion patterns across samples without assigning a definitive biochemical cause to the observed mismatches.

To determine the number of reads required for reliable enrichment estimates, we benchmarked ODam using subsampled datasets ranging from 1,000 to tens of millions of reads from black robin, *Drosophila,* and white rhinoceros. Combined enrichment scores were unstable at low read counts, particularly below 500,000 reads, but converged as the number of reads increased. Estimates based on one million or more reads were consistent across the tested samples (Figure S1). Based on these results, we selected one million eligible mapped reads as the default for estimating oxidative-style transversion enrichment.

#### Data acquisition

We retrieved publicly available whole-genome sequencing data for 600 samples representing 14 taxa from the NCBI Sequence Read Archive (SRA). We selected accessions to include both modern and historical (museum) or ancient samples for each taxon (Table S1). We downloaded the data using fastq-dump from the NCBI SRA Toolkit v3.0.7 (citation). As our benchmarking showed that one million mapped reads were sufficient for ODam, we limited downloads to the first 10 million sequencing spots per accession (-N 1 -X 10000000) to reduce computational costs. For runs containing fewer than 10 million spots, we downloaded the entire dataset.

#### Data processing

All accessions were processed with PlainMap v0.1(16) with parameters set for each specific data type. PlainMap used fastp v1.0.1 for read preprocessing (17), BWA v0.7.17-r1188 for alignment (18), and SAMtools v1.13 for BAM processing (19). Each sample of modern, historical, and ancient samples was mapped using the modern, ancient-all, and ancient-fast modes, respectively. For each taxon, reads from all individuals were mapped to the same taxon-specific reference genome, chosen primarily from the study that produced the sequencing data or, where unavailable, from the closest related species with an available assembly. We downloaded reference genomes for all taxa from NCBI (TableS1), except the bowhead whale (*Balaena mysticetus*), for which the reference genome was obtained from the bowhead whale genome resources (http://www.bowhead-whale.org/). PlainMap generated mapping statistics for each sample (TableS1), including the number of raw and trimmed reads, mapped reads, endogenous fraction, duplication rate, and mean depth. Based on these statistics, samples with more than 1 million uniquely mapped reads ($n = 575$) were retained for further analyses.

We applied ODam to the final BAM files, specifying the corresponding reference genome for each sample. We randomly sampled one million eligible reads per sample using a fixed random seed (--random-seed 1). To investigate potential relationships with other damage processes and specimen age, we assessed correlations between combined transversion enrichment scores, 5′ C>T misincorporation frequencies, and sample age.

#### Empirical data analyses

#### Reference Genome

For white rhino and black robin, scaffolds with less than a length of 1MB are removed; following that, sex-linked scaffolds are identified and removed using SexChromMinimapCall (citation) with the default minimum fraction threshold of 0.8 (min-frac 0.8). The chromosome-level assembled genomes of *Ceratotherium simum cottoni* (GCA_021442165.1) and *Taeniopygia guttata* (GCF_048771995.1) were used as targets for the white rhino and black robin, respectively. For Drosophila, we obtained the reference genome assembly from NCBI (GCF_000001215.4) and excluded the X, Y, and mitochondrial chromosomes from the assembly for further downstream analysis.

For the population analyses of black robin, *Drosophila,* and white rhino, the complete sequencing data were downloaded from the NCBI SRA for all samples included in these analyses. Reads were processed and mapped with the same pipeline (method: data processing).

#### Oxidative-style damage simulations

To investigate the effects of oxidative-style damage on downstream genomic analyses, we extended SCAR (12) with a module for simulating G>T and C>A misincorporations in sequencing reads. The module uses position-specific mismatch profiles generated by ODam to introduce oxidative-style errors, with probabilities varying according to the distance from the nearest read end. For each simulation, SCAR requires a baseline profile from the original sample and a target profile representing the desired damage level. ODam estimates excess G>T and C>A mismatch rates using G>C and C>G mismatches as their respective background controls. SCAR then calculates the difference between the target and baseline excess mismatch rates at each position. Positive differences determine the probability of introducing the corresponding substitution, while negative differences are set to zero. This approach accounts for excess mismatches already present in the original sequencing reads.

We applied this module to modern *Drosophila* and black robin datasets using empirical historical damage profiles. For *Drosophila*, we selected 14 modern samples with excess mismatch rates ranging from $4.2 \times 10^{-4}$ to $5.1 \times 10^{-4}$ and three historical samples (SRR23876570, SRR23876571 and SRR23876572) with rates of $1.46 \times 10^{-3}$, $2.08 \times 10^{-3}$ and $3.21 \times 10^{-3}$, respectively. For black robin, we selected seven modern samples and three historical samples (BRH14, BRH08 and BRH17) with excess mismatch rates of $3.7 \times 10^{-4}$, $7.6 \times 10^{-4}$ and $9.2 \times 10^{-4}$, respectively. These historical samples represented low, intermediate, and high levels of oxidative-style damage within each species.

We applied each historical damage profile to every modern sample of the corresponding species, generating 42 simulated *Drosophila* and 21 simulated black robin datasets. The resulting excess mismatch rates ranged from $1.44 \times 10^{-3}$ to $3.21 \times 10^{-3}$ in *Drosophila* and from $4.1 \times 10^{-4}$ to $9.8 \times 10^{-4}$ in black robin. We subsequently mapped the simulated reads using PlainMap in Ancient-all mode, downsampled the resulting BAM files to approximately 8× coverage and estimated heterozygosity using the same procedures as for the empirical samples.

#### Heterozygosity estimation using ANGSD

For black robin and *Drosophila*, we analysed 153 modern, historical and damage-simulated samples, comprising 29 modern, nine historical and 21 damage-simulated black robin samples, and 40 modern, 12 historical and 42 damage-simulated *Drosophila* samples. We additionally analysed high-coverage white rhinoceros samples. We downsampled mapped alignments to a target coverage of 8× using rasusa aln (38). We calculated site allele frequency likelihoods using ANGSD v0.921 (39) (-doSaf 1) with the GATK genotype likelihood model (-GL 2). We required minimum mapping and base qualities of 30 (-minMapQ 30, -minQ 30), retained only uniquely mapped reads (-uniqueOnly 1), excluded triallelic sites (-skipTriallelic 1) and required a minimum site depth of five (-setMinDepth 5). To minimise the effects of cytosine deamination, we excluded transitions (-noTrans), restricting heterozygosity estimation to transversions.

For each individual, we estimated the folded site frequency spectrum using realSFS, setting the expectation-maximisation convergence tolerance to $1 \times 10^{-8}$. We supplied the corresponding reference genome as both the reference and ancestral sequence. We calculated individual heterozygosity as the second value of the realSFS output, corresponding to the heterozygous class, divided by the sum of all output values. We applied identical filtering and estimation procedures across modern, historical, and damage-simulated samples.

#### Heterozygosity estimation using ATLAS

We additionally estimated autosomal heterozygosity using ATLAS (40) across the same 171 empirical and simulated datasets used for ANGSD analyses, all at approximately 8× coverage. To calibrate sequencing-error models, we selected 10 million conservation-ranked autosomal sites for each species. For black robin, we transferred high-scoring GERP sites from great tit (Parus major) (41) to the robin reference genome using 100-bp flanking sequences, BWA-MEM alignment, and ATLAS liftOver. We retained alignments with mapping quality ≥30 and selected the highest-scoring eligible sites. For Drosophila, we selected the 10 million highest-scoring sites with positive phyloP scores from the dm6 27-way alignment track, restricting the selection to autosomes (42). For white rhinoceros, we transferred human autosomal conserved elements with phastCons scores ≥300 from the hg38 100-vertebrate alignment track to the CerSimSim1.0 reference genome using liftOver with a minimum match of 95% (43). We retained intervals fully contained within autosomal contigs, merged overlapping intervals while retaining the highest source score, and selected the 10 million highest-ranked non-overlapping bases. We used conservation scores to prioritise calibration sites rather than assuming these sites were invariant within each species.

For each sample, we independently estimated sequencing-error parameters using ATLAS estimateErrors with --ploidy 1. The error model incorporated an intercept, base quality, read position, sequence context, fragment length, and mapping quality. We applied minimum mapping and base quality thresholds of 30 and 20, respectively, and excluded reads with more than 10% soft-clipped bases or 5% mismatches. We initially allowed up to 200 expectation-maximisation iterations. For models without reported convergence, we repeated the estimation using the same parameters, increasing the maximum number of iterations to 1,000 and setting the log-likelihood convergence threshold to $10^{-6}$. We replaced the original estimates only when the refitted model reported convergence and produced a valid heterozygosity estimate.

We estimated autosomal heterozygosity using ATLAS summaryStats with each sample’s error model and the HKY85 estimator. Evaluation regions covered the full autosomal reference FASTA for each species, totalling 884.6 Mb for black robin, 110.3 Mb for *Drosophila*, and 2,311.1 Mb for white rhinoceros. We excluded species-specific calibration sites from heterozygosity estimation and applied the same read and base filters used during error-model calibration. The resulting HKY85_het values represent per-site heterozygosity estimates across the evaluated autosomal reference, subject to masking and quality filters.

#### Population structure analysis

We assessed population structure using genotype likelihood-based principal component analysis (PCA) with ANGSD v0.921 (39) and PCAngsd v1.36.4 (44). We downsampled all BAM files to approximately 8× coverage and calculated genotype likelihoods using the GATK model (-GL 2), exporting them in Beagle format (-doGlf 2). We required minimum mapping and base qualities of 30 (-minMapQ 30, -minQ 30), excluded triallelic sites and transitions (-skipTriallelic 1, -rmTrans 1), and applied a minimum minor allele frequency of 0.05 and a SNP significance threshold of $10^{-6}$. We required data from at least 20 individuals for Drosophila and 14 for black robin. PCAngsd estimated covariance matrices from the genotype likelihoods, which we decomposed using eigen() in R to obtain principal components.

To investigate whether oxidative-style damage could distort population structure, we performed separate baseline and damage-simulated PCAs using 40 modern *Drosophila* and 29 modern black robin individuals. We replaced 14 *Drosophila* or seven black robin individuals with damage-simulated counterparts, using three historical damage profiles for each species: SRR23876570, SRR23876571 and SRR23876572 for *Drosophila*, and BRH14, BRH08 and BRH17 for black robin. We analysed each damage profile separately, retaining the same individuals and filtering parameters between baseline and simulated analyses. We compared the resulting population groupings, individual PCA positions and variance explained by the first two principal components to assess whether simulated damage altered the inferred population structure.

### Supplementary Figures

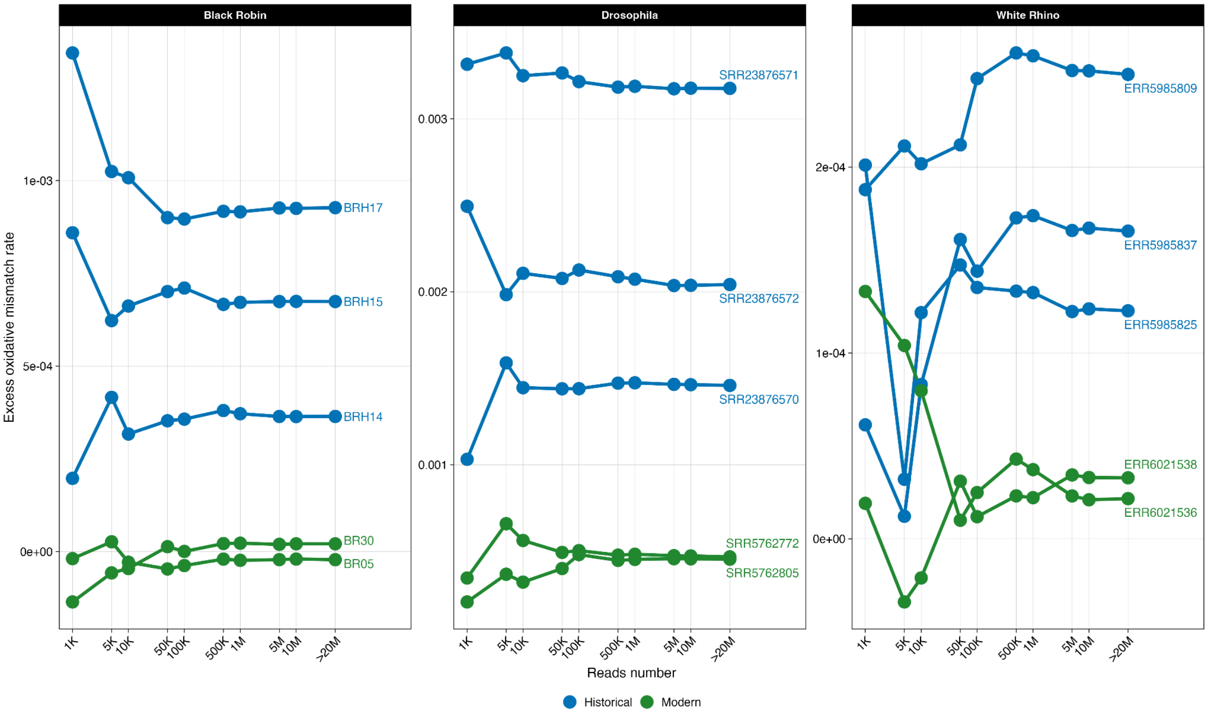

**Supplementary figure S1: Excess oxidative mismatch rate benchmarking.** We estimated the excess oxidative (G→T/C→A) mismatch rate on random subsamples of reads from historical and modern samples of three species: black robin, *Drosophila,* and white rhinoceros. Subsample sizes run from 1,000 to >20 million reads. Each line follows one sample, labelled by its sample or accession. From about 1 million reads onward, estimates for every sample stabilize.

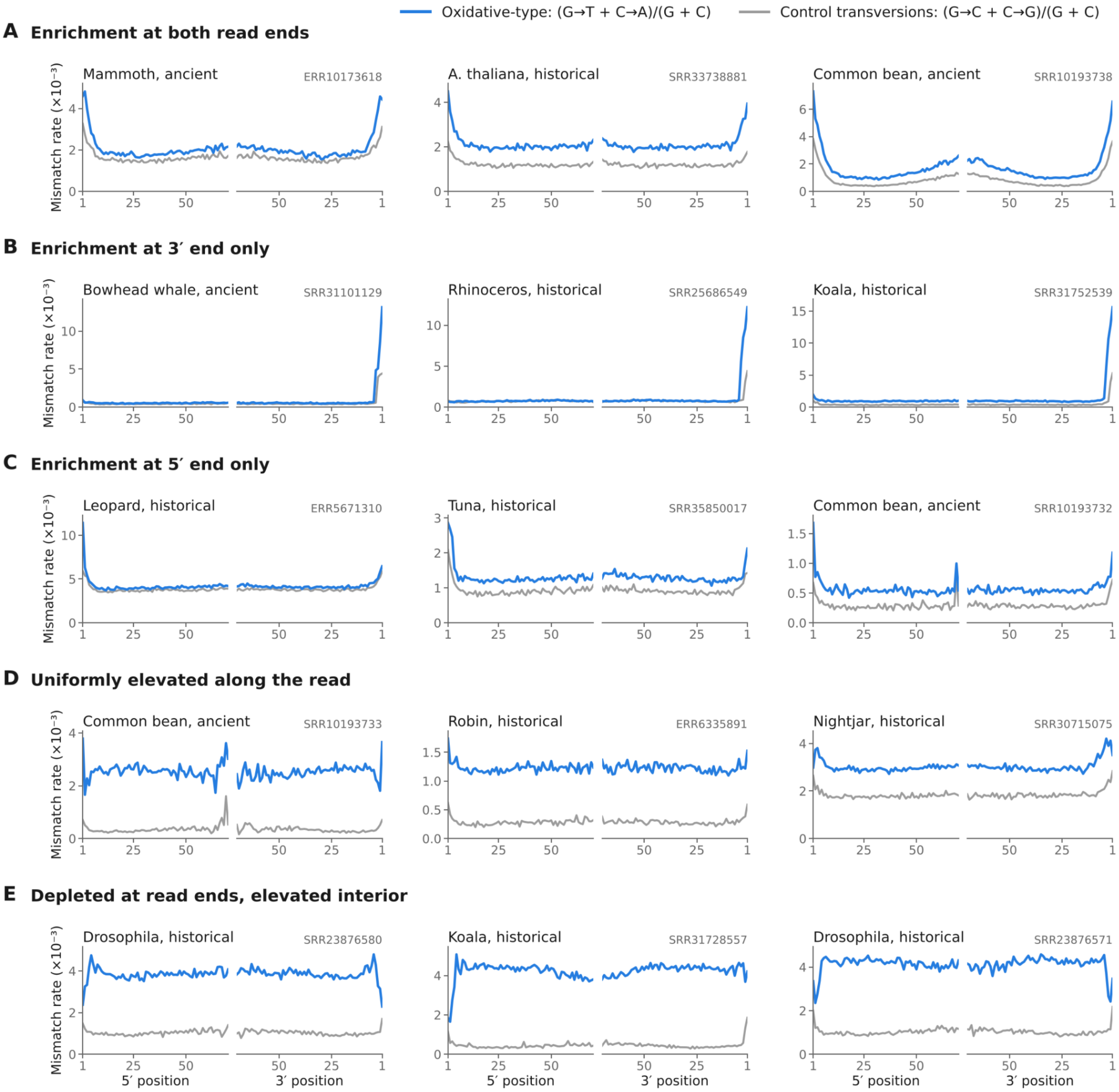

**Supplementary figure S2: Positional distribution of oxidative-style mismatches in representative ancient and historical samples.** Mismatch frequencies estimated using ODam at successive positions from the 5′ and 3′ read ends. Representative samples illustrate variation in positional mismatch patterns, including terminal enrichment, terminal depletion, and relatively uniform frequencies across reads.

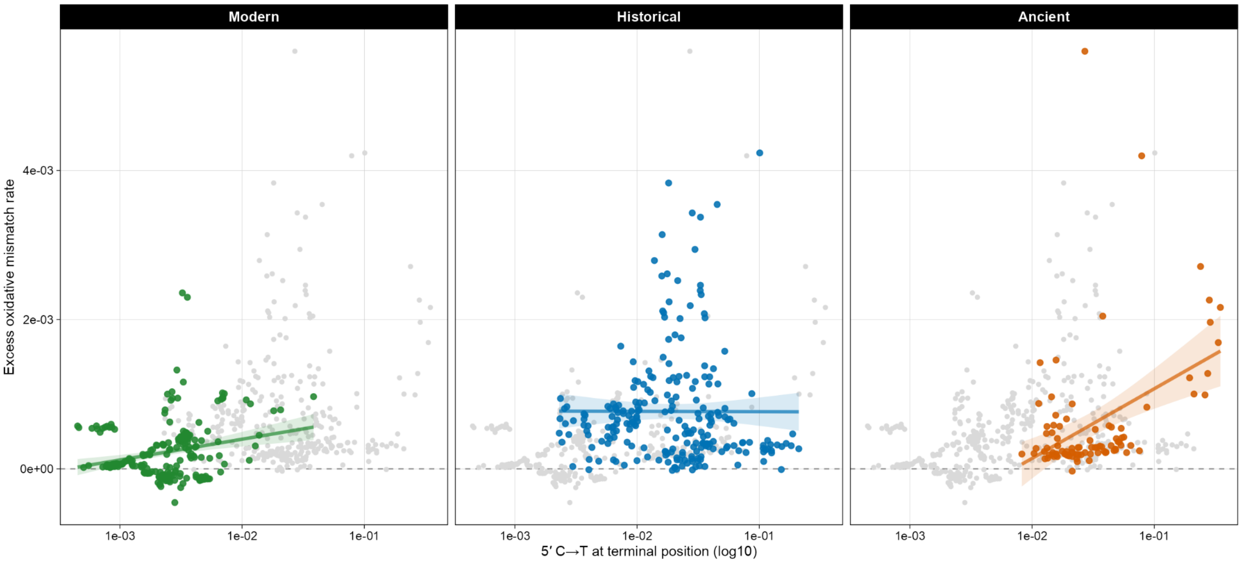

**Supplementary figure S3: Association of ODam excess mismatch rates with conventional deamination estimates.** Each point plots the ODam excess oxidative mismatch rate against its conventional deamination estimate: the frequency of C→T substitutions at the first 5′ read position (mapDamage). Panels show modern (n = 256), historical (n = 230) and ancient (n = 89) samples. Solid lines are least-squares linear regressions of the excess mismatch rate on log10(5′ C→T), fitted separately for each sample category. Shaded bands are the 95% confidence intervals of the fitted regression line.

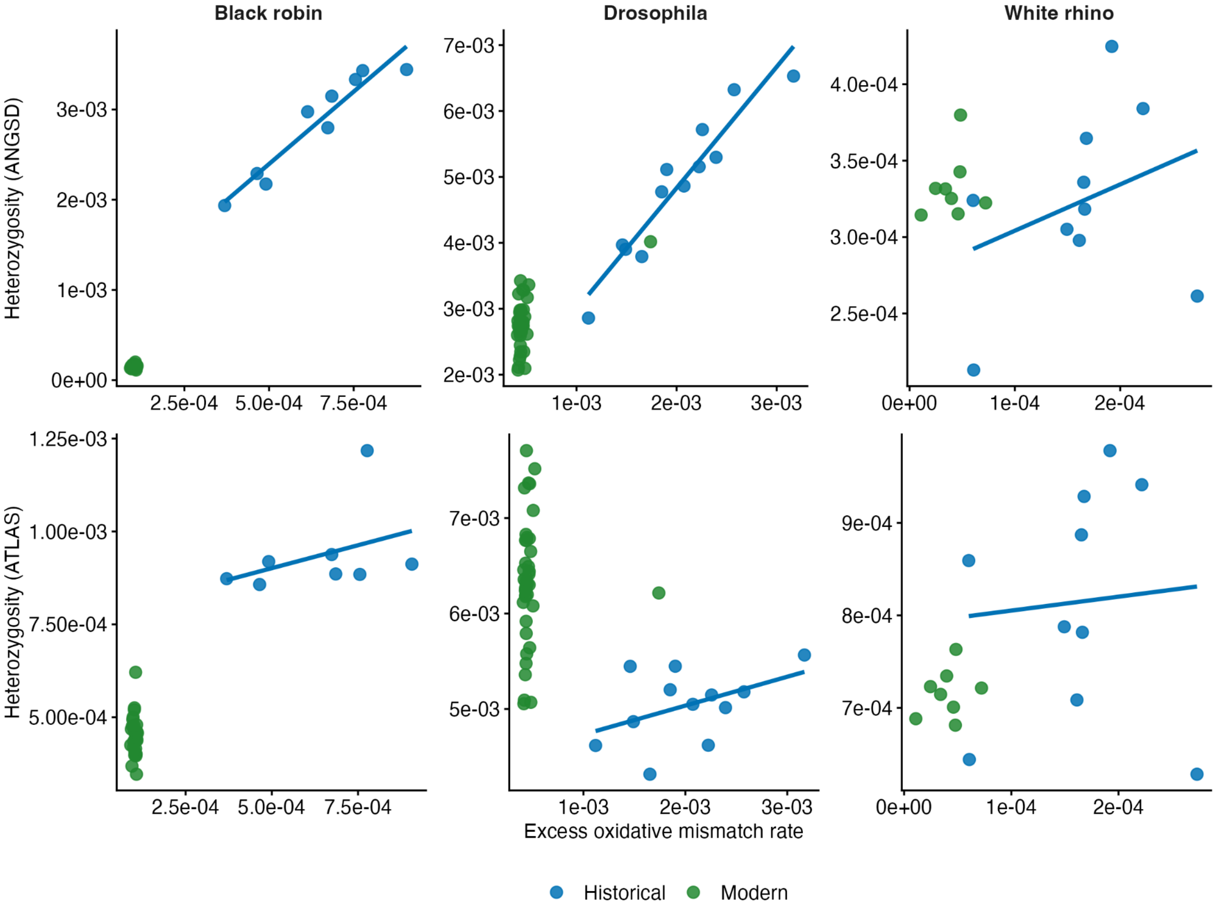

**Supplementary figure S4: Correlation between excess oxidative mismatch rate and heterozygosity in historical and modern samples.** Heterozygosity estimated with ANGSD (top row) and ATLAS (bottom row) plotted against the excess oxidative mismatch rate for black robin, *Drosophila* and white rhino. Blue points are historical samples and green points are modern samples. Blue lines show linear regressions fitted to historical samples only. Positive slopes indicate that higher oxidative damage is associated with higher heterozygosity. With ANGSD, heterozygosity in historical samples increases strongly with oxidative damage in black robin ($r = 0.954$) and *Drosophila* ($r = 0.952$), and weakly in white rhino ($r = 0.324$). With ATLAS, this relationship is much weaker (black robin $r = 0.385$, *Drosophila* $r = 0.448$, white rhino $r = 0.078$).

### Supplementary tables

#### Supplementary table S1. Overview of taxa and genomic datasets included in this study.

| Taxon | Common Name | Ancient/ Historical | Modern | Total | Project Ids | Reference Genome | Citations |
|---|---|---|---|---|---|---|---|
| *Apis mellifera* | Honey bee | 22 | 20 | 42 | PRJEB16533 | GCA_003314205.1 | (20) |
| *Arabidopsis thaliana* | Thale cress | 21 | 11 | 32 | PRJNA1269104 | GCF_000001735.4 | (21) |
| *Balaena mysticetus* | Bowhead whale | 36 | 12 | 48 | PRJNA1174153, PRJNA643010 | http://www.bowhead-whale.org/ | (22, 23) |
| *Caprimulgus europaeus* | European nightjar | 15 | 10 | 25 | PRJNA1162521 | GCF_907165065.1 | (24) |
| *Ceratotherium simum* | White rhinoceros | 30 | 22 | 52 | PRJEB45263, PRJNA394025 | GCF_000283155.1 | (25) |
| *Diceros bicornis* | Black rhinoceros | 16 | 20 | 36 | PRJNA1002571 | GCA_013634535.1 | (26) |
| *Drosophila melanogaster* | Fruit fly | 23 | 42 | 65 | PRJNA945389, PRJNA390275 | GCF_000001215.4 | (14, 27) |
| Elephantidae | Mammoth/ Elephant | *Mammuthus* -17 | *Elephas maximus* - 5, *Loxodonta africana* - 9 | 31 | PRJEB59491; Lynch et al. 2015; Campbell-Staton et al. 2021; Reddy et al. 2015; Tollis et al. 2021 | GCF_030014295.1 | (22, 28–31) |
| *Panthera leo/spelaea* | Lion/Cave lion | *Panthera spelaea* - 7 | *Panthera leo* - 7 | 14 | PRJEB83684, PRJNA611920 | GCF_018350215.1 | (32) |
| *Panthera pardus* | Leopard | 18 | 5 | 23 | PRJEB43565 | GCF_000181335.1 | (33) |
| *Petroica traversi* | Black robin | 17 | 35 | 52 | PRJEB46470 | GCA_025920805.1 | (15) |
| *Phascolarctos cinereus* | Koala | 37 | 20 | 57 | PRJNA1198700 | GCF_002099425.1 | (34) |
| *Phaseolus vulgaris* | Common bean | 29 | 26 | 55 | PRJNA574560, PRJNA573595 | GCF_000499845.2 | (35, 36) |
| *Thunnus thynnus* | Atlantic bluefin tuna | 31 | 12 | 43 | PRJNA1238330 | GCF_963924715.1 | (37) |

| | | | | |
|---|---|---|---|---|
| Total | | | 256 | 575 |
